# KRAS allelic imbalance defines recurrent allelic-ratio patterns associated with basal-like transcriptional phenotypes in pancreatic ductal adenocarcinoma

**DOI:** 10.64898/2026.12.24.776637

**Authors:** Alex Chauvin, Brice Chanez, Françoise Silvy, Julie Roques, Loïc Moubri, Pauline Moussard, Odile Gayet, José Adélaïde, Arnaud Guille, Emilie Mamessier, Jerome Cros, Nicolas Fraunhoffer, Nelson Dusetti, Eric Mas

## Abstract

Mutant KRAS dosage has been associated with disease progression and survival in pancreatic ductal adenocarcinoma (PDAC), but its distribution across patient-derived models remains poorly characterized.

We quantified KRAS allelic imbalance (AI) using droplet digital PCR in a large panel of patient-derived models, including 118 patient-derived xenografts (PDX) and 135 patient-derived organoids (PDO), and integrated these measurements with transcriptomic and clinical data.

Gaussian mixture modeling identified four recurrent modes of KRAS allelic ratios. These allelic-ratio classes were concordant in 52 of 61 matched PDX/PDO pairs, supporting relative stability during sequential model derivation. In 108 transcriptionally characterized PDX, higher KRAS AI was associated with less differentiated transcriptional states. Basal-like tumors displayed significantly higher KRAS AI than classical tumors across multiple published classification systems. KRAS AI also inversely correlated with PAMG differentiation scores. In metastatic disease, exploratory analyses associated high versus near-balanced KRAS AI with shorter overall survival in the PDX cohort (HR = 2.82, 95% CI 1.05–7.58, p = 0.040).

KRAS allelic imbalance identifies recurrent allelic-ratio patterns associated with basal-like transcriptional phenotypes in PDAC. These findings support the evaluation of KRAS AI as a quantitative stratification variable in clinical and translational studies, while its prognostic and therapeutic relevance requires further validation.

## Introduction

Pancreatic ductal adenocarcinoma (PDAC) is projected to become the second leading cause of cancer-related death worldwide by 2030 [1, 2]. Despite therapeutic advances, the 5-year survival rate remains low, around 10-13%, and the incidence of early-onset disease is increasing [2, 3]. This poor prognosis largely reflects late diagnosis and limited efficacy of current treatments. Surgical resection remains the only curative option but is feasible in only a minority of patients [4, 5]. In addition, targeted therapies and immunotherapy have shown limited benefit in PDAC compared with other malignancies [5]. These limitations underscore the need to better understand the molecular determinants of PDAC progression and to identify robust biomarkers to improve patient stratification and therapeutic decision-making.

The marked inter-patient heterogeneity of PDAC represents a major challenge for patient stratification and has prompted the development of transcriptomic approaches to predict treatment response [6, 7]. Activating mutations in KRAS occur in more than 90% of cases and represent the central oncogenic driver of the disease [8, 9]. KRAS encodes a GTPase that regulates key downstream signaling pathways, including PI3K/AKT/mTOR, RAF/MEK/ERK, and RAL/NF-κB, thereby promoting proliferation, survival, and cellular plasticity [8, 9]. Although different KRAS variants have been associated with variable biological and clinical profiles [10, 11], accumulating evidence indicates that KRAS-driven oncogenic signaling is not solely determined by mutational status but is also modulated by gene dosage and mutant allele frequency. More broadly, copy number alterations affecting key oncogenes and tumor suppressor genes, including CDKN2A, TP53, SMAD4, KRAS, and MYC, are major determinants of PDAC biology and clinical outcome [12–15]. These observations suggest that tumor behavior may depend not only on the presence of driver mutations but also on their quantitative genomic configuration.

In this context, KRAS allelic imbalance (AI), defined as an unequal representation of mutant and wild-type KRAS alleles, has emerged as a potential layer of genomic heterogeneity [16]. Tumors may retain a balanced configuration with one mutant and one wild-type allele or acquire imbalance through gain of the mutant allele or loss of the wild-type allele, including loss of heterozygosity (LOH). Previous studies have shown associations of increased KRAS mutant dosage or variant allele frequency with advanced disease and adverse clinical outcomes [17, 18]. However, the distribution and reproducibility of KRAS allelic ratios across patient-derived models remain less well characterized. In particular, it remains unclear how reproducible ddPCR-derived allelic ratios relate to transcriptional phenotype and tumor evolution.

Moreover, previous studies have used tumor sequencing and allele-specific copy-number approaches, sometimes with tumor enrichment, while the relationship between KRAS AI and established transcriptomic classifications warrants further study in large collections of patient-derived models. Direct quantification of KRAS allelic proportions across large panels of epithelial-enriched preclinical models, including matched samples derived from the same patient, has not been systematically performed. In this context, the use of patient-derived organoids (PDO), which are largely epithelial, and patient-derived xenograft (PDX) models, in which the human stromal compartment is progressively replaced by murine stroma, could enable a more tumour-specific quantification of allelic imbalance in the human KRAS gene when using human-specific assays.

In this study, we used droplet digital PCR (ddPCR) to quantitatively assess KRAS allelic imbalance in a large collection of PDX and PDO, two complementary preclinical models that preserve key genomic features of PDAC. The molecule counting provided by ddPCR enables precise measurement of mutant and wild-type KRAS alleles [19, 20]. By leveraging matched models derived from the same patients, we evaluated the concordance of KRAS allelic ratios during model derivation.

We then integrated these measurements with transcriptomic stratification to test whether KRAS AI defines recurrent allelic-ratio patterns between models and to assess their association with transcriptional phenotype and clinical outcome. We hypothesized that these states would correspond to biologically distinct tumor states and would be associated with established transcriptional phenotypes and patient prognosis.

## Materials and methods

### Patient samples and overall model strategy

PDAC samples were collected from three expert clinical centers within the PaCaOmics clinical trial (number 2011-A01439-32), following approval by the appropriate institutional review boards. Written informed consent was obtained from all patients and recorded in a centralized database. All procedures involving human participants were performed in accordance with the relevant guidelines and regulations, including the Declaration of Helsinki. All animal experiments were approved by the local ethics committees of Aix-Marseille University under the French national ethical approval framework (protocol numbers APAFIS#44353 and APAFIS#9562). All animal experiments were conducted in accordance with European Directive 2010/63/EU and French national regulations and are reported in accordance with the ARRIVE guidelines.

Patient-derived models were initially established either as PDX or as PDO, depending on the initial processing route of the tumor sample. When feasible, secondary models were subsequently generated from the primary model, allowing paired PDX and PDO to be obtained, generally through sequential model derivation. The list of models and their derivation pathways is provided in Supplementary Table 1, in which each model is annotated with model identifier, model type, tumor origin, and derivation pathway, allowing reconstruction of matched pairs and model transitions. In a small number of cases (n=2), patient-derived primary cell cultures (PDC) were used as an intermediate or reference model for subsequent model establishment. In these instances, PDX and/or PDO models were derived from primary cultures rather than directly from tumor tissue. These cases are explicitly annotated in Supplementary Table 1 and represent rare exceptions that do not impact the overall structure or interpretation of matched model relationships.

### Generation of patient-derived xenografts (PDX)

For tumors initially established as PDX, fresh PDAC tissue was mechanically fragmented, mixed with 100 µL of Matrigel, and implanted subcutaneously into NMRI nude mice (Swiss Nude Mouse Crl: NU(lco)-Foxn1nu; Charles River Laboratories, Wilmington, MA), as previously described [21, 22]. Tumors were allowed to grow until they reached approximately 1 cm³. The maximal tumor burden permitted by the ethics committee was 1 cm³, and this limit was not exceeded in any experiment. Mice were euthanized by isoflurane inhalation (3% in oxygen, using a calibrated vaporizer) followed by cervical dislocation.

To generate organoids from established PDX tumors, xenograft tissue was excised under sterile conditions, minced into small fragments, and dissociated using the Tumor Dissociation Kit (Miltenyi Biotec, Paris, France) according to the manufacturer’s instructions [22, 23]. Residual undigested material was further incubated with Accutase (Sigma-Aldrich, Lyon, France) at 37°C for 30 min. The resulting suspension was filtered through a 100 µm cell strainer and embedded in 150 µL of growth factor-reduced Matrigel (Corning, Boulogne-Billancourt, France) in 12-well plates.

Organoids were cultured in pancreatic organoid feeding medium consisting of Advanced DMEM/F12 supplemented with 10 mM HEPES, 1× GlutaMAX, and penicillin/streptomycin (Thermo Fisher Scientific, Courtaboeuf, France), together with 100 ng/mL recombinant human FGF10, 50 ng/mL recombinant human EGF (PeproTech, Neuilly-sur-Seine, France), 100 ng/mL recombinant human Noggin (Bio-Techne, Rennes, France), 30% (v/v) Wnt3a-conditioned medium, 10% (v/v) RSPO1-conditioned medium, 10 nM human gastrin, 10 mM nicotinamide, 1.25 mM N-acetylcysteine (Sigma-Aldrich), 1× B27 supplement (Invitrogen, Villebon-sur-Yvette, France), 500 nM A83-01, and 10.5 µM Y-27632 (Tocris, Noyal-Châtillon-sur-Seiche, France). Cultures were maintained at 37°C in a humidified atmosphere containing 5% CO₂, and the medium was renewed every 3-4 days [22, 23].

### Generation of patient-derived organoids (PDO)

For tumors initially established as PDO, samples were obtained from endoscopic ultrasound-guided fine-needle aspiration (EUS-FNA) biopsies from patients with PDAC. PDO cultures were established using the same organoid culture conditions described above, following mild enzymatic dissociation of tumor material with the Tumor Dissociation Kit (Miltenyi Biotec) [22, 24]. For routine passaging, organoids were dissociated with Accutase (Thermo Fisher Scientific) and re-plated as required. To generate PDO-derived xenografts (PDOX) from organoids, PDO were mixed with 100 µL of Matrigel and implanted subcutaneously into nude mice as described above.

### KRAS mutational analysis and droplet digital PCR

KRAS allelic imbalance was quantified using droplet digital PCR (ddPCR), which enables absolute and robust quantification of target DNA [19, 20]. KRAS mutation analysis was performed using the QX200 AutoDG Droplet Digital PCR System (Bio-Rad, California, USA) together with the IDKRAS-3X kit (idSolutions, France), a ready-to-use multiplex assay designed for the detection and quantification of mutations in exon 2 (p.G12A/C/D/F/R/S/V and p.G13C/D/R/S), exon 3 (p.Q61E/H/K/L/R/P), exon 4 (p.A146T/P/V and p.K117N), and the wild-type allele. All assays were performed according to the manufacturer’s instructions.

Data were analyzed using QuantaSoft software (version 2.1.0.25, Bio-Rad), and fractional abundance was calculated as follows: AI (%) = mutant KRAS molecule number/ (mutant KRAS molecule number + wild-type KRAS molecule number) × 100. This allelic ratio does not directly determine absolute KRAS copy number per tumor cell, allele-specific copy-number configuration, or ploidy. Mutation positivity was defined as a fractional abundance ≥ 0.1%. The NIH/3T3 mouse fibroblast cell line was used as a control for PDX-derived samples. Indeed, in PDX-derived samples, the use of a human-specific KRAS assay was essential to avoid amplification of the murine Kras locus and to restrict allelic imbalance quantification to the human neoplastic compartment. KRAS mutational status was determined by Sanger sequencing for exon 2 codon 12 mutations and by next-generation sequencing (NGS) for exon 3 codon 61 mutations. Four PDX and seven PDO models carrying wild-type KRAS were excluded from the allelic imbalance analysis. In addition, six Q61-mutant PDX models were excluded because the exon 3 ddPCR assay cross-reacted with murine wild-type Kras, precluding reliable quantification of KRAS AI. The final dataset comprised 118 PDX and 135 PDO models with quantifiable KRAS allelic ratios.

### Definition of KRAS allelic imbalance classes

To identify recurrent allelic-ratio patterns, we modeled the distribution of KRAS AI values using a Gaussian mixture approach optimized by Bayesian Information Criterion (BIC). Because the PDO cohort was larger, its KRAS AI measurements were used for this analysis. Values above 95% were excluded from the mixture modeling and classified as showing near-complete mutant allele predominance (AI >95%). Mixture modeling with equal variance across components was then applied to the remaining values using mclust v6.1.2 [25].

The optimal model identified four modes, and each sample was assigned to the closest mode mean. Based on these results, models were classified as low AI (AI<42.71%), near-balanced AI (42.71-58.33%), intermediate AI (58.33-71.68%), high AI (71.68-95%), or near-complete mutant AI (AI >95%). Available mutation annotations for a selected set of genes were used descriptively in Supplementary Figure 1; they do not provide KRAS allele-specific copy number or ploidy measurements. The gene-panel annotations were produced by targeted next-generation sequencing of tumour DNA using the capture panel described in Bertucci et al. [26].

### RNA-sequencing and transcriptomic analyses

Among the 118 PDX models included in the study, 108 underwent bulk RNA sequencing. RNA extraction from PDX tumors was performed as previously described by Duconseil et al. [27]. Briefly, total RNA was isolated using the RNeasy Mini Kit (Qiagen, Courtaboeuf, France). mRNA libraries were prepared using the TruSeq Stranded mRNA LT protocol (Illumina, Evry, France) following oligo-dT capture, and paired-end sequencing was performed by AROS Applied Biotechnology A/S (Aarhus, Denmark).

RNA-seq reads were aligned with STAR v2.7.10b [28] against the human GRCh38 and mouse GRCm39 reference genomes using Ensembl release 113 annotation. To distinguish human tumor-derived reads from murine reads, xenograft sorting was performed using xengsort v2.0.9 [29]. Gene-level quantification was obtained with featureCounts v2.0.1 [30], and gene identifiers were mapped to gene symbols using biomaRt. For transcriptomic subtype assignment, gene counts were normalized using upper-quartile normalization and log2-transformed. For the specific analysis of KRAS expression, gene counts were normalized using the trimmed mean of M-values (TMM) method and expressed as log2(CPM + 1).

Transcriptomic phenotypes were assigned using PAMG [31], PurIST [32], and the classifiers described by Moffitt et al. [33], Puleo et al. [34], Collisson et al. [35], Bailey et al. [36], and Chan-Seng-Yue et al. [17]. Each sample was assigned to the class with the highest mean expression of its signature genes, after merging and normalizing the transcriptomic dataset across models. The code is available on Zenodo (see Code availability).

### Statistical analysis

Statistical analyses were performed using R (version 4.2.2) unless otherwise specified. Continuous variables were compared using the Mann-Whitney U test or Jonckheere-Terpstra test, as appropriate. Categorical variables were analyzed using Cochran-Armitage’s and Jonckheere-Terpstra’s tests, in order to also consider the hierarchy among the defined classes. Correlations between continuous variables were assessed using Spearman’s rank correlation coefficient, except for the correlation between RNA-seq-derived mutant KRAS allele fractions and ddPCR measurements, which was assessed using Pearson’s correlation coefficient. Differences in total KRAS expression across AI classes were assessed using the Kruskal–Wallis test. All analyses were performed on non-missing data. Sample sizes for each analysis are indicated in the corresponding figure legends. Jonckheere–Terpstra tests were applied to evaluate monotonic changes in KRAS AI distribution across ordered subtypes (from Classical B to Basal-like A). KRAS AI classes were ordered by increasing mutant-allele fraction (Low < Near-balanced < Intermediate < High < Near-complete AI), as defined in the Methods. The subtypes defined by Chan-

Seng-Yue [17] were ordered from the most classical to the most basal-like phenotype, following Chan-Seng-Yue [17]: Classical B < Classical A < Basal-like B < Basal-like A. Basal-like A, the most aggressive subtype in that study, was placed last. The hybrid subtype was not considered separately because it is not defined by a specific transcriptional signature. Each PDX was assigned to the subtype with the highest signature score.

Survival analyses were performed using the Kaplan-Meier method, and differences between groups were evaluated using the log-rank test. Hazard ratios (HR) and 95% confidence intervals (CI) were estimated using univariate Cox proportional hazards models. Patients were stratified according to KRAS allelic imbalance classes, and analyses were performed separately for localized and metastatic cohorts to account for potential confounding effects of disease stage. When a patient contributed both a primary-tumour and a metastasis model (four patients), both models were kept and Cox models used a robust variance clustered by patient.

All statistical tests were two-sided, and p-values < 0.05 were considered statistically significant. No adjustment for multiple testing was applied given the exploratory nature of the analyses. In the absence of naturally distributed values, distribution comparison between different modalities was performed using the Mann-Whitney (2 groups) test. In order to account for the ordering of the allelic imbalance classes, the Cochran-Armitage (in the case of comparison between two modalities) and the Jonckheere-Terpstra (for more than two modalities) tests were considered.

### Use of artificial intelligence

During the preparation and revision of this manuscript, the authors used ChatGPT (OpenAI) and Claude (Anthropic) to assist with language editing, scientific writing, text organization, preparation of the responses to reviewers, code refactoring and consistency checks of the computational analyses. All analyses were rerun using the refactored scripts, yielding identical results. All AI-assisted content and code were critically reviewed and verified by the authors, who take full responsibility for the accuracy and integrity of the work.

## Results

### KRAS allelic imbalance defines recurrent allelic-ratio patterns in PDAC

To characterize the quantitative landscape of KRAS allelic proportions in PDAC, we measured KRAS AI by ddPCR across a large panel of patient-derived models, including 118 PDX and 135 PDO (Figure 1a-b). Consistent with previous reports [37, 38], G12D was the most frequent KRAS mutation (54.2% in PDX and 57.0% in PDO), followed by G12V (30.5% and 26.7%, respectively) and G12R (12.7% and 8.1%, respectively). Q61-mutant PDX models were excluded from these calculations because KRAS AI could not be reliably quantified in these models.

**Figure 1.**
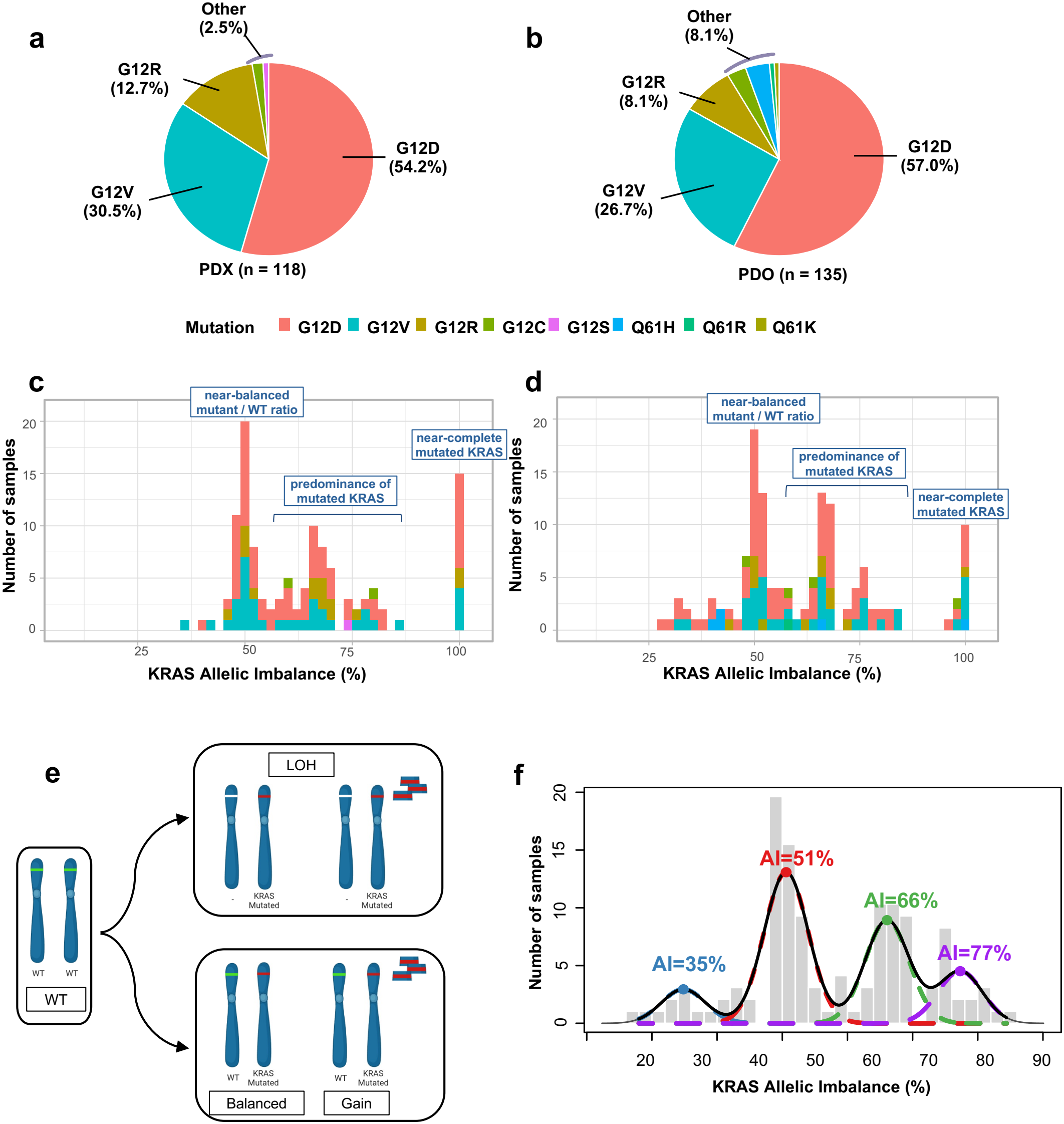
KRAS mutation spectrum and allelic-ratio distribution across PDAC preclinical models. (a–b) Distribution of KRAS mutation subtypes in patient-derived xenografts (PDX, n = 118) and patient-derived organoids (PDO, n = 135) with quantifiable KRAS allelic ratios. Q61-mutant PDX models were excluded because of assay cross-reactivity with murine Kras. (c-d) Distribution of KRAS allelic-ratio across PDX and PDO models. Bars are color-coded by KRAS mutation subtypes. (e) Illustrative schematic of possible KRAS allelic configurations (not assigned by ddPCR): wild-type (WT), balanced (WT/KRAS Mutated), gain (WT/KRAS Mutated with additional copies), and loss of heterozygosity (LOH) (loss of the wild-type allele with retention or amplification of the mutant allele). (f) Density distribution of KRAS allelic imbalance (AI) in PDO models with Gaussian mixture modeling (BIC-optimized), identifying four modes centered at ∼35%, 51%, 66%, and 77%, described here as low, near-balanced, intermediate, and high KRAS AI classes.

Across models, KRAS AI displayed a broad and continuous distribution spanning from balanced levels of wild-type and mutant to near-complete predominance of the mutant allele. Initial stratification based on allelic proportions suggested the presence of recurrent ranges of allelic-ratio values (Figure 1c-e). However, the distribution was not uniform and suggested an underlying structured organization. To define the AI classes, we applied BIC-optimized Gaussian mixture modeling. This analysis identified four modes in PDO samples, centered at 35%, 51%, 66%, and 77% KRAS AI with a standard deviation of 3.4% for each mode (Figure 1f). These modes describe recurrent allelic ratios, namely low, near-balanced, intermediate and high KRAS AI classes, respectively; their underlying absolute copy-number configurations were not determined by ddPCR. To further characterize the genomic context of KRAS allelic imbalance, we examined co-occurring driver gene alterations across PDO models stratified by KRAS AI class (Supplementary Figure 1). Recurrent alterations in major PDAC driver genes, including TP53, CDKN2A, SMAD4, and BRCA2, were observed across all KRAS AI classes without a clear enrichment pattern in any specific AI class. This descriptive comparison does not establish whether KRAS AI is independent of other genomic alterations or mutational burden.

Together, these results confirm that KRAS allelic imbalance shows recurrent modes within a continuous distribution of allelic ratios across PDAC models, providing a quantitative framework for stratifying tumors based on KRAS allelic proportions.

### KRAS allelic imbalance is largely concordant during model derivation in matched preclinical PDAC systems

To assess whether KRAS AI classes are retained during model derivation, we compared classifications across matched preclinical models derived from the same patient. Comparative analysis of all matched PDX and PDO pairs (n=61) revealed a high degree of concordance in KRAS AI classification (Figure 2a), indicating concordance of allelic-ratio classifications across these model transitions.

**Figure 2.**
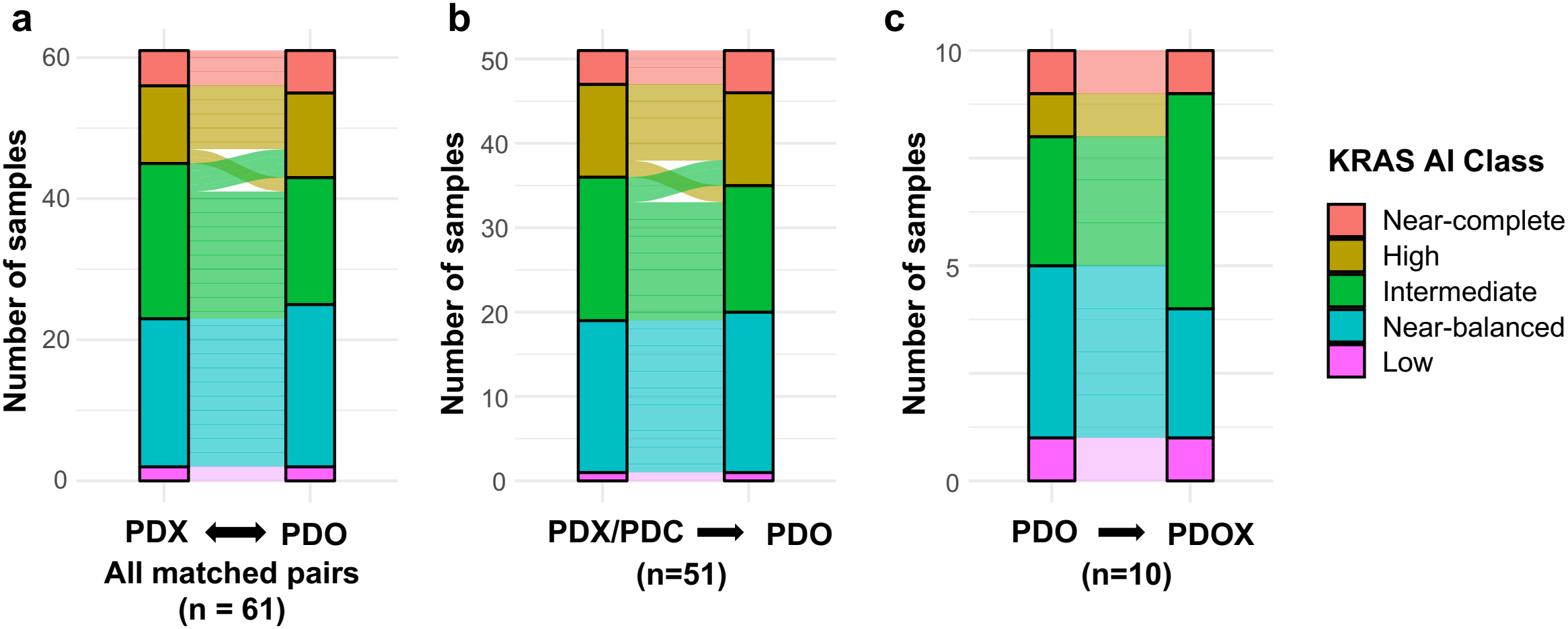
KRAS allelic-ratio concordance during sequential derivation of matched PDAC models Alluvial plots illustrating concordance of KRAS AI classes between matched models derived from the same patient. (a) Global comparison of all matched PDX and PDO pairs, irrespective of the direction of derivation. Of the 61 matched pairs, 52 (85.2%) were concordant and 9 (14.8%) were discordant. (b) Matched pairs in which PDO were derived from PDX or PDC models (50 PDX-derived pairs and one PDC-derived pair). Of the 51 pairs, 44 (86.3%) were concordant and 7 (13.7%) were discordant. (c) Matched pairs in which PDO-derived xenografts (PDOX) were established from PDO. Of the 10 pairs, 8 (80.0%) were concordant and 2 (20.0%) were discordant. Model identifiers and continuous KRAS AI measurements for all discordant pairs are provided in Supplementary Table 1.

We next assessed the stability of KRAS AI during model derivation by analyzing matched pairs according to the direction of model establishment. This included cases where PDO were derived from PDX or PDC (PDX/PDC-to-PDO; Figure 2b) and conversely where PDO-derived xenografts (PDOX) were established from PDO (PDO-to-PDOX; Figure 2c). Across all matched pairs, 52 out of 61 pairs (85%) retained the same KRAS AI class, indicating concordance of allelic-ratio classifications through model transitions. This consistency was observed irrespective of the direction of derivation, with concordance rates of 86% (44/51, including one PDC-derived pair) for transitions to PDO and 80% (8/10) for PDO-to-PDOX transitions.

These findings demonstrate that KRAS AI is largely maintained across preclinical model systems and experimental transitions. This concordance does not establish whether KRAS AI was preserved from the original patient tumor. Direct comparisons with the tumors of origin would be required to assess that point.

### KRAS allelic imbalance is associated with basal-like transcriptional phenotypes in PDX models

We next investigated the relationship between KRAS AI and transcriptional phenotypes in PDAC. Given their broader transcriptomic diversity and closer representation of tumor-derived phenotypes, transcriptomic analyses were primarily performed using PDX models [39]. We first assessed this association using the clinically relevant PurIST classifier [32]. When KRAS AI was analyzed as both a continuous and categorical variable, basal-like tumors consistently exhibited significantly higher levels of allelic imbalance compared to classical tumors (p<0.001; Figure 3, PDX cohort, n=108). Notably, no near-balanced AI models were observed within the basal-like subtype, indicating a strong enrichment of allelic imbalance states in basal-like transcriptional phenotypes. We next asked whether KRAS AI translates into differences in KRAS expression in the 108 PDX with RNA-seq (Supplementary Figure 2). Total KRAS expression increased from near-balanced to intermediate and high AI (Spearman ρ=0.36, p=4.3×10^-4^, near-complete AI excluded; Jonckheere-Terpstra p=6×10^-4^), whereas near-complete AI models showed lower expression (Supplementary Figure 2a-b). The fraction of RNA-seq reads carrying the mutant KRAS codon closely matched the AI measured by ddPCR (Pearson r=0.95), indicating that allelic imbalance is preserved at the transcript level.

**Figure 3.**
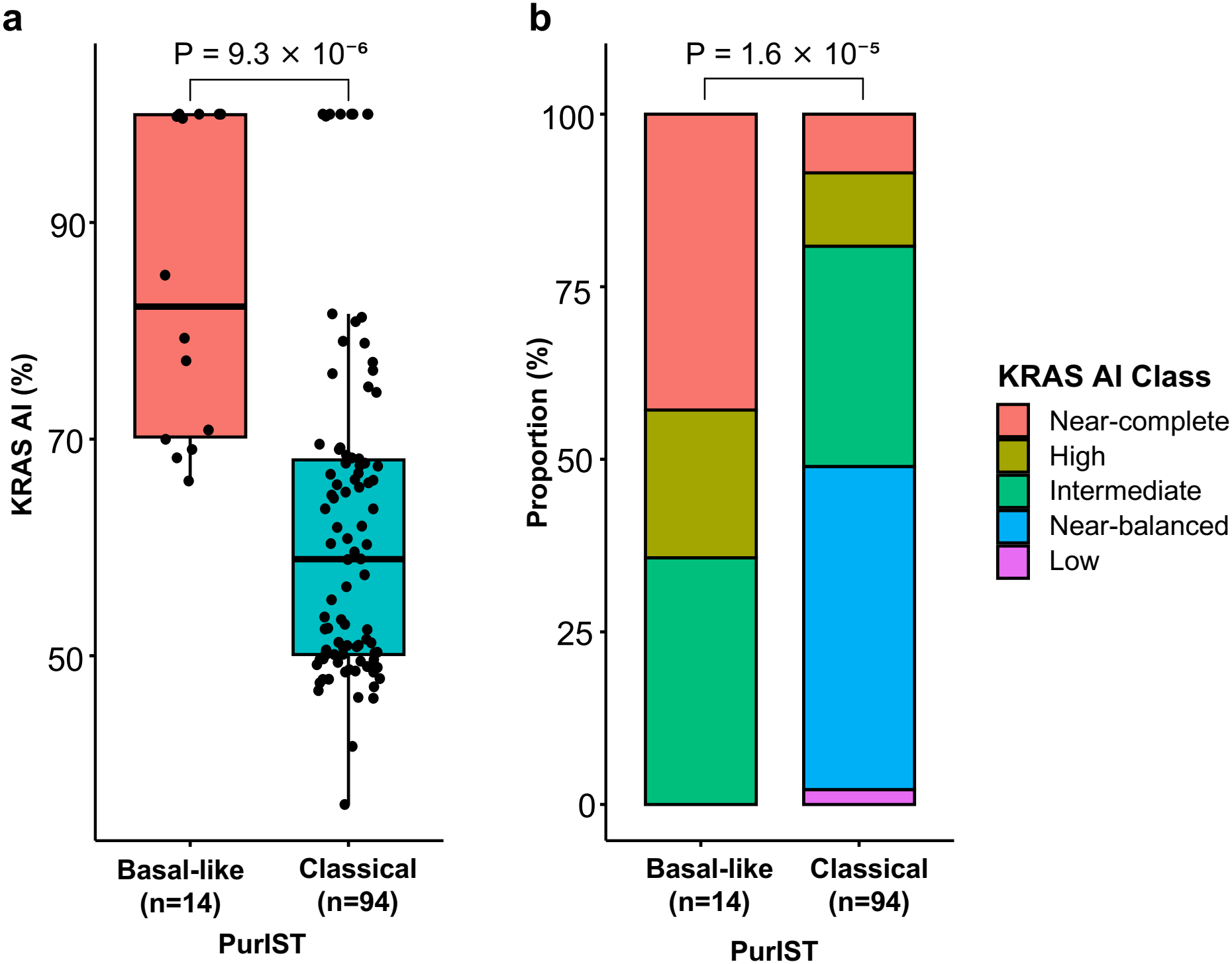
KRAS allelic imbalance is associated with basal-like transcriptional phenotype. (a) KRAS AI in basal-like versus classical tumors defined by the PurIST classifier in PDX models (Mann-Whitney U test, p=9.3e-06). (b) Distribution of KRAS AI classes across PurIST subtypes (Cochran-Armitage trend test, p=1.6e-05).

To determine whether this relationship was classifier-dependent, we extended the analysis across multiple published PDAC transcriptomic classification systems, including those described by Moffitt et al. [33], Puleo et al. [34], Collisson et al. [35], Bailey et al. [36], and Chan-Seng-Yue et al. [17]. Across Bailey’s (p=0.0025), Moffitt’s (p=8e-05), Puleo’s (p=0.00034), Collisson (p=0.036) and Chan-Seng-Yue (p=0.0086 comparing Basal like A to the Classical A phenotype) classifiers, higher KRAS AI was associated with basal-like, quasi-mesenchymal and squamous phenotypes, whereas lower AI levels were enriched in classical or progenitor subtypes (Supplementary Figure 3a-e). We next examined whether these associations were also observed when KRAS AI was analyzed as a categorical variable. Similar findings were observed for the different phenotype classifiers: Bailey’s (p = 0.00243), Moffitt’s (p = 3.64 × 10⁻) and Puleo’s (p = 0.000107) (Supplementary Figure 3f-h). In this analysis, the comparisons between Collisson or Chan-Seng-Yue classes were not found to be significant, while no quasi-mesenchymal or basal-like A/B subtypes were found to be balanced (Supplementary Figure 3i, j). These concordant results across published classification frameworks indicate that higher KRAS AI is associated with basal-like transcriptional phenotypes in this PDX cohort.

We further evaluated this relationship using the Pancreatic Adenocarcinoma Molecular Gradient (PAMG) score, a continuous transcriptional differentiation score [31]. KRAS AI showed a significant inverse correlation with PAMG values (Spearman’s ρ=-0.28, p=0.004), indicating that higher allelic imbalance is associated with less differentiated transcriptional states in KRAS-mutant models (Supplementary Figure 4a). This association was also observed across discrete KRAS AI classes, with higher imbalance class tumors exhibiting the lowest PAMG scores (Jonckheere-Terpstra’s test, p=0.012; Supplementary Figure 4b).

Together, these findings demonstrate that KRAS AI is strongly and consistently associated with transcriptional de-differentiation in the analyzed PDX cohort, positioning KRAS allelic proportion as a quantitative genomic feature linked to tumor cell state.

In a preliminary analysis focusing on PDO models, PDO derived from metastatic lesions exhibited numerically higher KRAS AI than those from primary tumors (p=0.069; not statistically significant). To decipher the contribution of the disease stage, a control on the AI across sample source and disease status was performed, but no significance was found among the different groups. However, matched primary-metastasis pairs from the same patients (n=4) showed heterogeneous trajectories, precluding conclusions regarding intra-patient evolutionary dynamics (Supplementary Figure 5).

### Exploratory association between KRAS allelic imbalance and overall survival in PDAC

To explore the potential clinical relevance of KRAS AI, we analyzed overall survival (OS) in patients from whom PDX and PDO models were derived. To limit potential confounding by disease stage, analyses were performed separately for localized resected and metastatic non-resected tumors.

In the PDX cohort, patients whose tumors were classified as high AI in models derived from localised disease showed numerically shorter OS compared to those with near-balanced AI (median OS: 16.8 vs 29.0 months; HR=2.66, 95% CI: 0.97-7.3, p=0.058; Figure 4a, c). In the metastatic PDX cohort (38 models from 36 patients), high AI was associated with shorter OS compared to near-balanced AI (median OS: 8.8 vs 9.6 months; HR = 2.82, 95% CI: 1.05–7.58, p = 0.040; Figure 4b, d). However, the overall comparison across all KRAS AI classes was not statistically significant (global log-rank p = 0.215).

**Figure 4.**
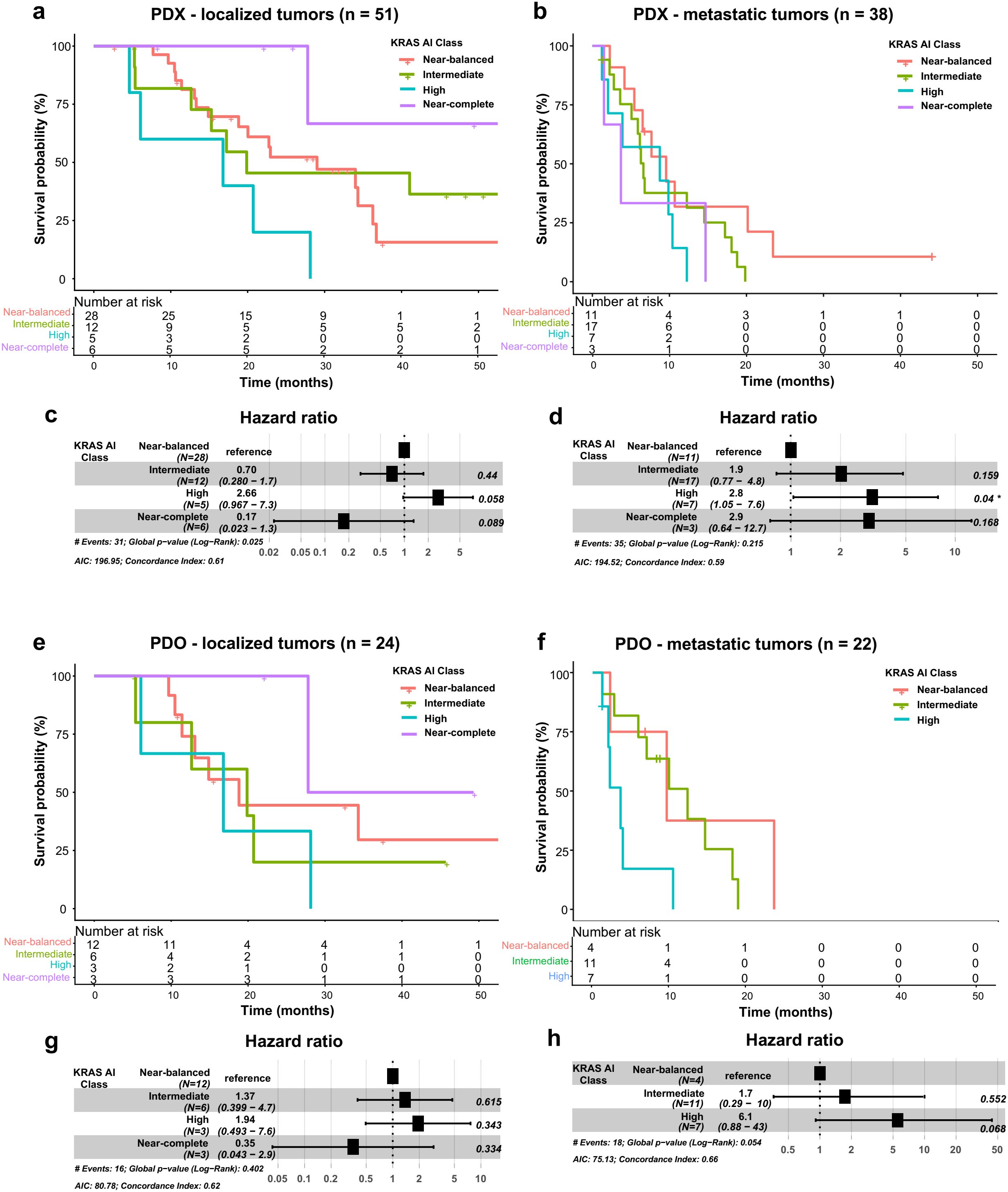
Exploratory association between KRAS allelic imbalance and overall survival. (a-b) Kaplan-Meier survival curves for patients stratified by KRAS AI class in PDX-derived cohorts (localized and metastatic). (c-d) Corresponding hazard ratios from Cox proportional hazards models (reference: near-balanced AI class). (e-f) Kaplan-Meier survival curves in cohorts defined using PDO models derived from localized and metastatic tumors. (g-h) Corresponding hazard ratios from Cox proportional hazards models. Model performance metrics including the Akaike Information Criterion (AIC) and concordance index (C-index) are reported.

In PDO models, estimates pointed in the same direction but did not reach significance. In patients with metastatic disease (22 models from 21 patients), high AI tumors showed shorter OS (median OS: 3.6 vs 9.6 months; HR = 6.15, 95% CI: 0.88–43.1, p = 0.068; Figure 4f, h). In PDO models derived from localized tumors, no statistically significant difference was detected (median OS: 16.8 vs 18.8 months; HR=1.94, 95% CI: 0.49-7.6, p=0.34; Figure 4e, g).

Overall, the comparison between high and near-balanced KRAS AI suggested an association with shorter survival in metastatic disease. Given the limited sample sizes and the absence of adjustment for multiple comparisons, these findings should be considered hypothesis-generating.

## Discussion

KRAS mutation is a defining feature of PDAC, yet its clinical and biological interpretation has often focused on mutation status, even though quantitative variation has also been investigated at the allelic level [17, 18]. In this study, we show that KRAS AI represents a structured and biologically relevant dimension of PDAC genomics. Across a large panel of patient-derived models, KRAS AI shows recurrent allelic-ratio modes, is largely concordant across sequentially derived models, and is associated with transcriptional phenotype. These recurrent modes do not, by themselves, establish distinct absolute genomic copy-number configurations. Notably, KRAS AI states were not associated with distinct patterns of co-occurring genomic alterations. The descriptive oncoplot does not establish independence from other genomic alterations.

The identification of four recurrent KRAS AI modes provides a quantitative framework for stratifying PDAC tumors. Our study also provides a systematically characterized collection of patient-derived PDAC models with quantitative assessment of KRAS AI across both PDX and PDO systems, which may serve as a resource for future investigations into the relationship between oncogenic KRAS dosage, tumor cell state, and therapeutic response. Interestingly, the allelic-ratio classes were largely concordant across sequentially derived PDX and PDO, without establishing concordance with the original tumors. An additional strength of this study lies in the model context used for KRAS AI quantification. This technical advantage is particularly important in PDAC, where stromal contamination represents a major limitation for accurate quantification of oncogenic allele dosage in primary tumor specimens. In bulk PDAC specimens, accurate estimation of oncogenic allele dosage is complicated by the extensive presence of stromal and non-neoplastic KRAS wild-type cells. In contrast, PDO are largely restricted to the epithelial tumor compartment, and in PDX models the human stroma is progressively replaced by murine stroma. Combined with the use of human-specific ddPCR assays, this enabled a more selective quantification of KRAS AI in the neoplastic compartment. Although PDO and PDX models may display transcriptomic differences [23, 39], our data indicate that KRAS allelic-ratio classes are generally maintained during the model transitions examined, reinforcing the robustness of this parameter.

This methodological framework, combining epithelial-enriched patient-derived models with quantification of KRAS allelic proportions by ddPCR and human-specific assays may serve as a blueprint for reproducible KRAS allelic-ratio assessment in future preclinical and translational studies, particularly as quantitative KRAS measurement becomes increasingly relevant in the context of KRAS-targeted therapies.

The strongest association identified in this study is between KRAS allelic imbalance and transcriptional tumor state. Increased KRAS AI was consistently associated with basal-like, squamous, or transcriptionally de-differentiated tumor states across multiple published transcriptomic classification systems [17, 33–36]. This convergence across classifiers derived from distinct cohorts and methodologies argues for an association between mutant KRAS allelic proportion and transcriptional phenotype.

The PAMG score provided a continuous measure of this association, with higher KRAS AI correlating with lower differentiation scores [31]. Previous studies in patient-derived PDAC models have associated transcriptional differentiation states with distinct metabolic profiles and glycosyltransferase expression patterns [40, 41]. These findings indicate that KRAS AI correlates with a continuous measure of transcriptional differentiation, concordant with results from the COMPASS trial where major KRAS allelic imbalances were associated with the basal-like phenotype in advanced PDAC [37]. Although a causal relationship cannot be established from the present data, these results are consistent with a possible relationship between mutant KRAS allelic proportion and tumor cell state. A separate multi-omics analysis combined the PAMG with immune features of the tumor microenvironment to improve prognostic stratification in PDAC [42].

Mechanistically, these observations are consistent with experimental evidence indicating that increased KRAS dosage amplifies downstream signaling and can influence transcriptional phenotypes. Studies in genetically engineered mouse models have shown that high mutant KRAS levels promote aggressive tumor phenotypes through enhanced MAPK/ERK activation [43], and KRAS dosage has been shown to modulate both MAPK and PI3K cascades [44]. Consistently, KRAS G12D-driven tumors exhibit enhanced proliferative and epithelial-to-mesenchymal transition programs that may contribute to transcriptional de-differentiation [45]. Although no functional experiments were performed in the present study, these precedents support a model in which quantitative KRAS signaling contributes to the establishment of de-differentiated tumor cell states observed here.

At the population level, PDO derived from metastatic lesions exhibited numerically higher KRAS AI (p=0.069) than those derived from primary tumors, without establishing selection for high mutant KRAS dosage during disease progression [17, 46]. This observation warrants investigation in larger matched cohorts.

From a clinical perspective, we observed that higher KRAS AI, particularly in the high-AI class, was associated with shorter overall survival across both PDX- and PDO-derived metastatic cohorts. Although these analyses are limited by cohort size and should be interpreted with caution, the similar direction of the observed associations across related model collections, despite limited statistical power, is notable. These findings are in agreement with previous studies reporting an association between KRAS variant allele frequency and patient outcome in PDAC [17, 18, 37, 47]. Together, these results suggest that KRAS allelic imbalance warrants further evaluation for potential prognostic relevance, although validation in larger, clinically annotated cohorts is required.

The development of KRAS-targeted therapies raises the question of whether allelic dosage may influence therapeutic response [48–50]. In this context, the identification of recurrent KRAS allelic-ratio patterns may provide a framework for future studies of oncogenic KRAS dependency. Such investigation may be particularly relevant in light of recent clinical advances with KRAS pathway inhibitors, which suggest that not all KRAS-mutant tumors respond uniformly. Differences in mutant KRAS copy number may modulate signaling intensity, pathway redundancy, and sensitivity to inhibition; these properties were not measured by ddPCR in this study. Consistently, basal-like PDAC cells, which we found to be enriched in high KRAS AI states, have been reported to exhibit increased sensitivity to KRAS pathway inhibition, whereas classical tumors display relative resistance [51]. Although not directly assessed in our study, these observations support the evaluation of KRAS allelic imbalance as a quantitative parameter for therapeutic stratification in future studies of KRAS-targeted strategies [52, 53]. Experimental intraductal transplantation models have also demonstrated RAS-associated transitions between transcriptional subtypes [54]. Our study was not designed to address the mechanistic basis of KRAS allelic imbalance, but rather to define and robustly quantify its association with tumor cell state and clinical outcome.

This study has several limitations. First, original patient tumor specimens were not available for paired KRAS AI assessment; consequently, model-to-model concordance could not establish fidelity to the tissue of origin. Second, differentiation was assessed transcriptomically rather than histologically, and no functional experiments were performed to establish a causal relationship between KRAS allelic proportions and transcriptional phenotype. Third, survival analyses were exploratory and limited by small subgroup sizes, partial patient overlap between the PDX and PDO cohorts, and the absence of adjustment for multiple comparisons and relevant clinical covariates. Consequently, these analyses cannot establish the independent prognostic value of KRAS AI. Finally, no genome-wide copy-number or ploidy measurements were available to establish absolute allele-specific KRAS copy number, loss of heterozygosity, or whole-genome doubling; the ddPCR-derived classes therefore describe allelic proportions rather than unique genomic configurations. Independent validation in clinically annotated tumor cohorts with matched allelic-ratio, transcriptomic, and clinical measurements remains necessary. Metastatic-site-specific analyses were not performed.

In conclusion, our study shows recurrent KRAS allelic-ratio patterns in patient-derived PDAC models associated with basal-like transcriptional phenotypes. These results support a model in which KRAS is not only mutated but quantitatively modulated, and position KRAS AI as a candidate stratification variable for future clinical and translational studies. The characterized collection of patient-derived models with integrated KRAS allelic-ratio, mutation-annotation, transcriptomic, and clinical data represents a resource available to the community to support such investigations.

## Data availability

The datasets generated and analyzed during the current study, including KRAS allelic imbalance measurements and, where available, transcriptomic profiles, mutational annotations and clinical data, are available from the corresponding author on reasonable request. The model collection described here, comprising 118 PDX and 135 PDO with integrated allelic-ratio, mutation-annotation, transcriptomic, and clinical characterization, represents a resource available to the scientific community for future investigations into KRAS dosage biology and therapeutic response in PDAC.

## Code availability

The custom code used for RNA-seq processing, KRAS allelic imbalance classification, transcriptomic subtype assignment, KRAS expression analysis and survival analyses is available on Zenodo at https://doi.org/10.5281/zenodo.24837840.

## Ethics approval and consent to participate

All procedures involving human samples were approved by the relevant institutional review boards within the PaCaOmics clinical trial (2011-A01439-32). All procedures involving human participants were performed in accordance with the relevant guidelines and regulations, including the Declaration of Helsinki. Written informed consent was obtained from all patients. Animal experiments were conducted in accordance with institutional guidelines and approved by the local ethics committees of Aix-Marseille University and under the French national ethical approval framework (APAFIS#44353 and APAFIS#9562).

Pancreatic organoids are archived in the Pathology Department biobank of Beaujon hospital, certified since 2011 according to the French norm NF S 96-900 (AFNOR certificate number:2011/40057.4). The collection CODECOH number is DC-2024-6281 and the transfer authorisation # is AC-2025-7067.

## Consent for publication

Not applicable.

## Additional Information Competing interests

N.D. is a co-founder and shareholder of Predicting Med and serves as a scientific consultant to Cure51. N.D. also reports non-financial support from Predicting Med and research grants and other support from Servier outside the submitted work. N.D. and N.F. are named inventors on patent application PCT/EP2022/065222, licensed to Predicting Med, relating to transcriptomic signatures for predicting chemosensitivity in pancreatic ductal adenocarcinoma. The remaining authors declare no competing interests.

## Funding

This work was supported by the Institut National du Cancer (INCa; grant numbers 2018-078, 2018-079, and 2019-037), Canceropole PACA, the Amidex Foundation, the ARC Foundation for Cancer Research, and the Institut National de la Santé et de la Recherche Médicale (INSERM). This work was supported by the French Research Network against Pancreatic Adenocarcinoma (FRAP), funded by the French National Cancer Institute (INCa) through the Research Network of Excellence program (grant number INCA2024-016 LABREXCMP FRAP).

## Authors’ contributions

ND conceived and coordinated the study and is the corresponding author. ND, Er.M and AC designed the study and wrote the manuscript. AC performed the bioinformatic analyses and contributed substantially to data interpretation under the supervision of NF. Em.M, JA and AG performed and supervised genomic analyses. FS carried out the droplet digital PCR (ddPCR) experiments. JR, LM, PM, OG and Er.M contributed to the establishment and development of patient-derived models. JC and BC contributed to the analysis of clinical data. All authors contributed to data interpretation, critically revised the manuscript, and approved the final version.

## Acknowledgements

We thank the patients who participated in this study and the clinical and technical staff at PaCaTeam involved in sample collection and model generation.

## List of abbreviations

PDAC: pancreatic ductal adenocarcinoma
KRAS: Kirsten rat sarcoma viral oncogene homolog
AI: allelic imbalance
PDX: patient-derived xenograft
PDO: patient-derived organoid
PDC: patient-derived cell culture
ddPCR: droplet digital PCR
PAMG: pancreatic adenocarcinoma molecular gradient
OS: overall survival

## Notes

https://doi.org/10.5281/zenodo.24837840

