## Supplementary Figures 1-5 for "KRAS allelic imbalance defines recurrent allelic-ratio patterns associated with basal-like transcriptional phenotypes in pancreatic ductal adenocarcinoma"

### Supplementary Figure 1

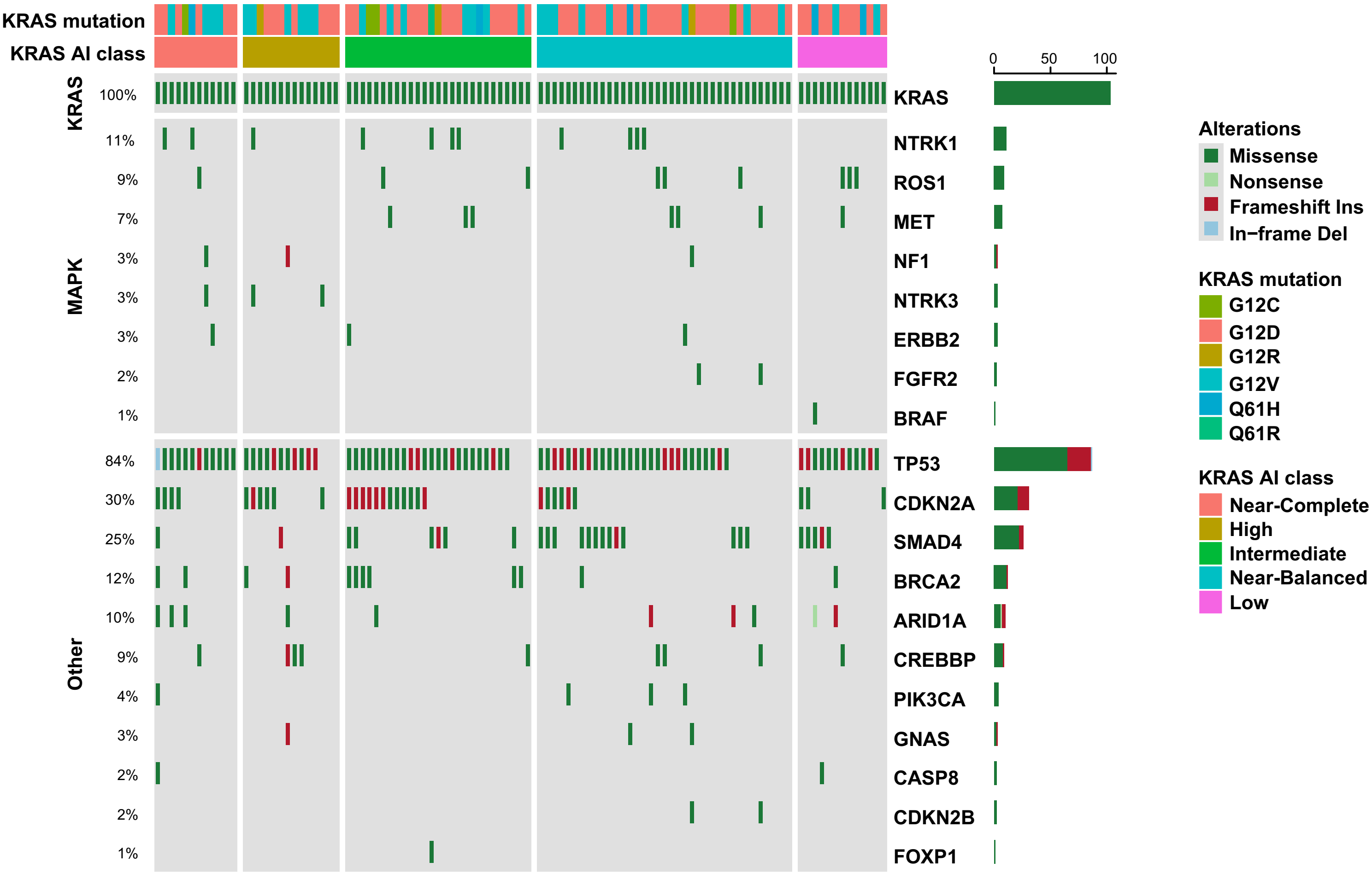

### Supplementary Figure 2

**a**

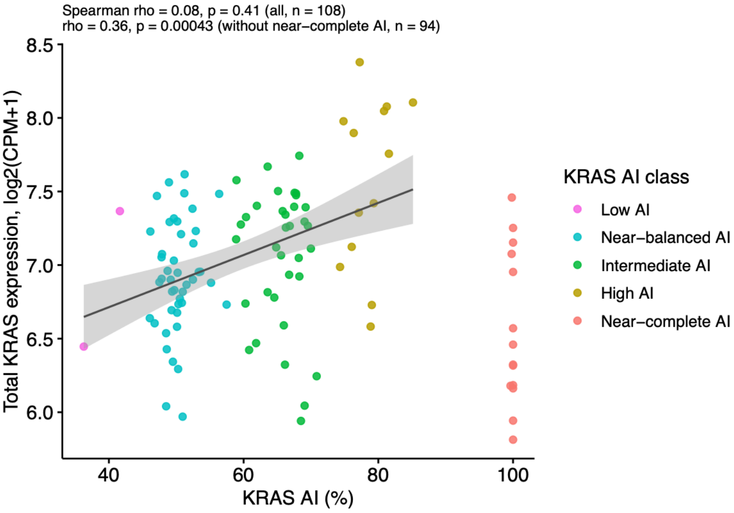


**b**

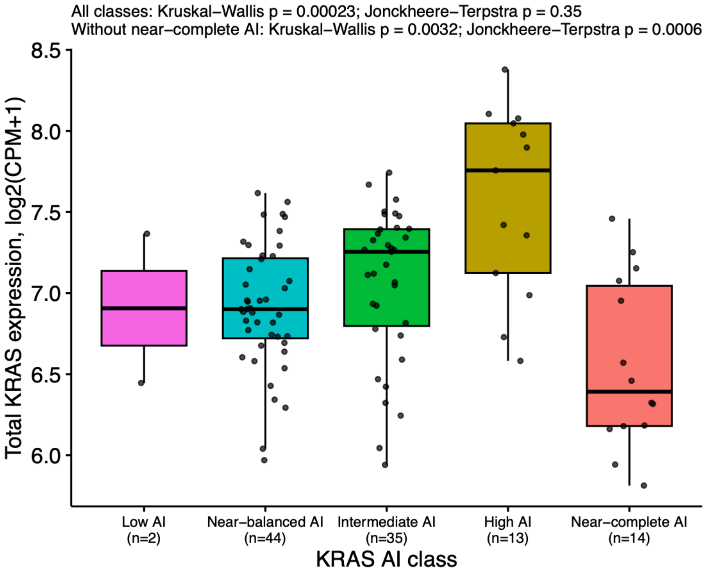

### Supplementary Figure 3

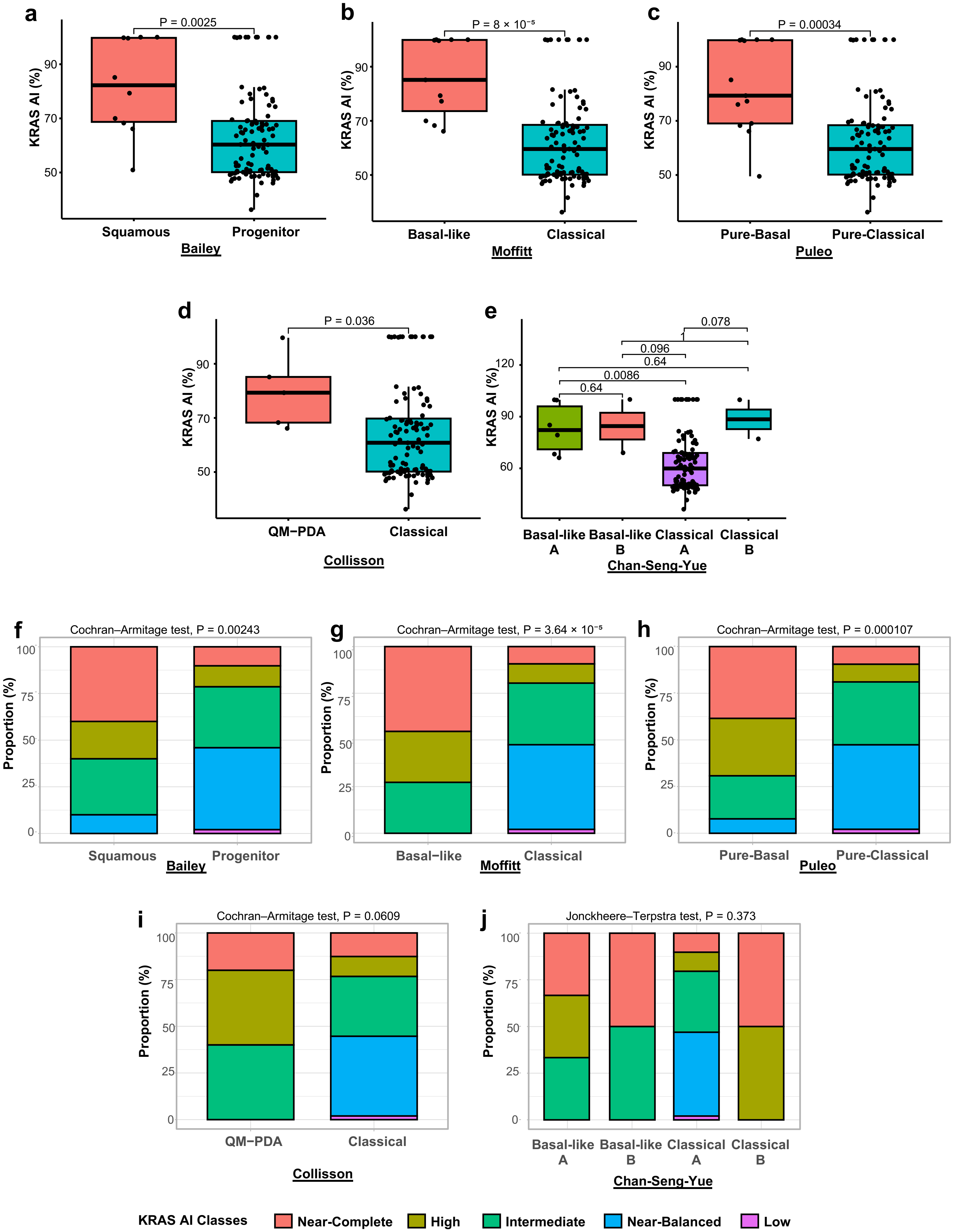

### Supplementary Figure 4

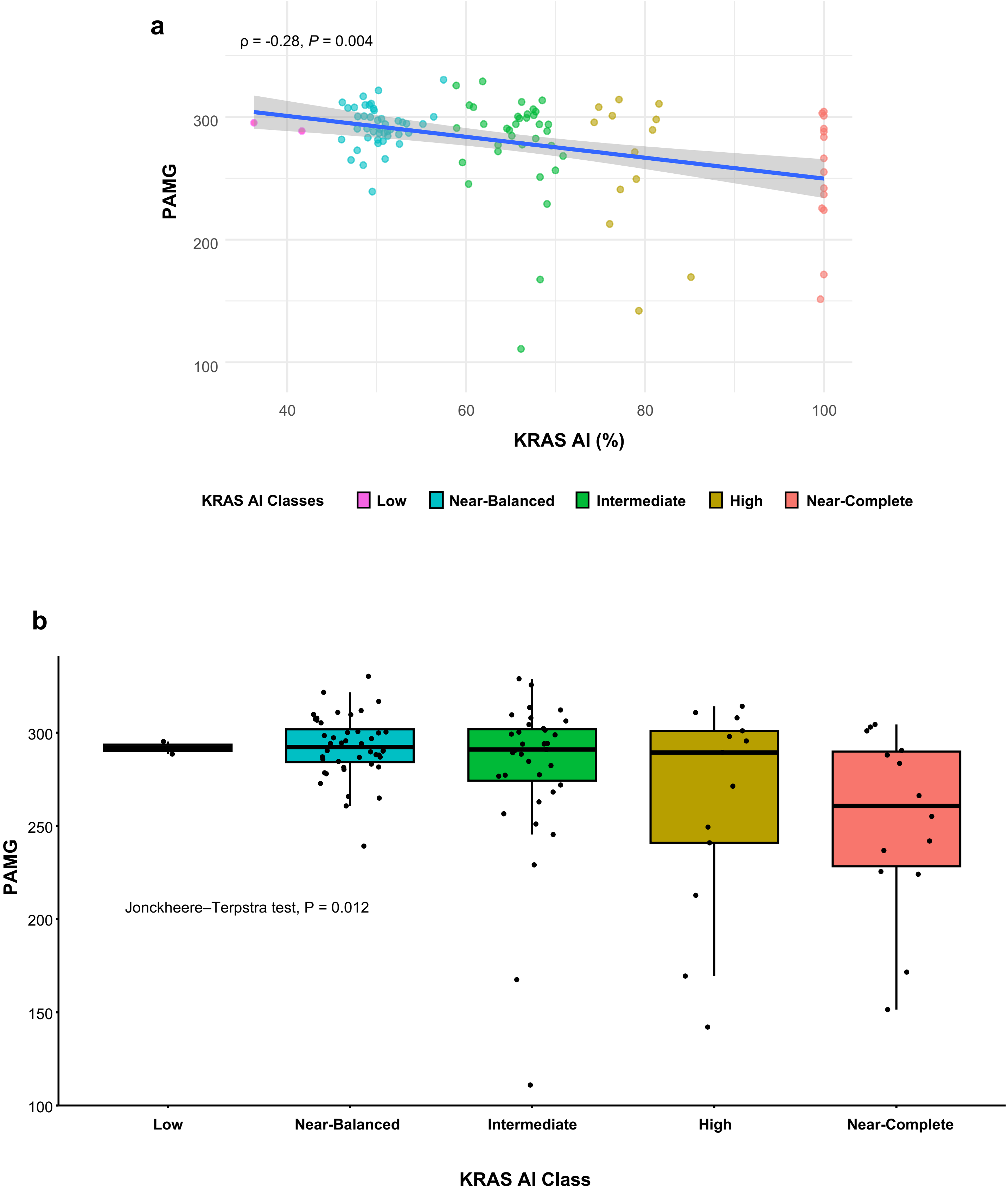

### Supplementary Figure 5

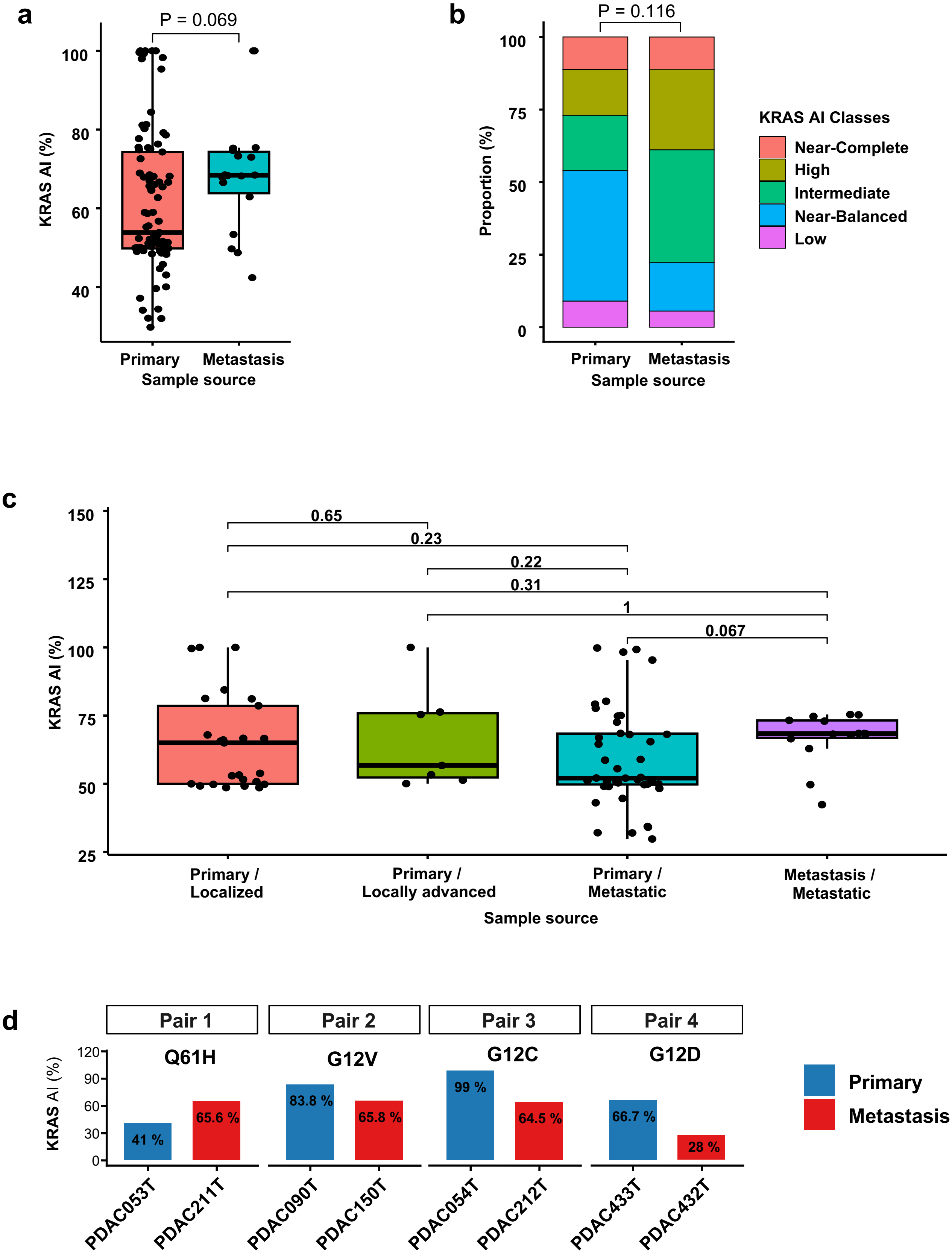
