## Supplementary Figure Legends for "KRAS allelic imbalance defines recurrent allelic-ratio patterns associated with basal-like transcriptional phenotypes in pancreatic ductal adenocarcinoma"

### Supplementary Figures

#### Supplementary Figure 1. Genomic alterations across KRAS allelic imbalance classes in PDAC organoid models

Oncoplot of available gene-level variant annotations in PDO models stratified by KRAS AI class. These annotations do not establish absolute KRAS allele-specific copy number or ploidy. Variants were obtained by targeted sequencing (see Methods). Each column corresponds to one PDO and each row to one gene. Top annotations indicate KRAS mutation subtype and AI class. Samples are grouped by KRAS AI class, and genes are organized by functional categories, including KRAS, MAPK pathway-related genes, and recurrently altered PDAC driver genes. Alterations are color-coded according to variant type. Left-side percentages and right-side bar plots indicate alteration frequencies across the cohort.

#### Supplementary Figure 2. Total KRAS expression according to KRAS allelic imbalance in PDX (n = 108).

(a) Total KRAS expression versus KRAS AI measured by ddPCR in PDX models. Points are coloured by KRAS AI class. The line and grey band show a linear fit with its 95% confidence interval, computed without near-complete AI models. Spearman correlations are given for all models (n = 108) and without near-complete AI (n = 94). (b) Total KRAS expression by KRAS AI class. Total KRAS expression was quantified using TMM-normalized human read counts and expressed as log2(CPM + 1). P-values are from

Kruskal-Wallis tests and from Jonckheere-Terpstra tests, for all classes and without the near-complete AI class.

**Supplementary Figure 3. KRAS allelic imbalance across PDAC transcriptomic classification systems**

(a-e) KRAS AI across subtypes defined by Bailey, Moffitt, Puleo, Collisson, and Chan-Seng-Yue (ordered as Basal-like A, Basal-like B, Classical A, Classical B, the Basal-like A class being the most aggressive subtype) classifiers in PDX models. Subtype distributions were compared using two-sided Mann-Whitney U tests for binary classes and pairwise comparisons for multi-class subtypes.

(f-j) Distribution of KRAS AI classes across subtypes. For binary classifications (f-i), Cochran-Armitage trend tests were used to assess the relationship between transcriptomic subtype and increasing KRAS AI. For multi-class subtype systems (j), Jonckheere–Terpstra tests were applied to evaluate monotonic change in KRAS AI distribution across ordered subtypes (from Classical B to Basal-like A). KRAS AI classes were ordered by increasing mutant-allele fraction (Low < Near-balanced < Intermediate < High < Near-complete AI), as defined in the Methods.

**Supplementary Figure 4. Relationship between KRAS allelic imbalance and PAMG differentiation score**

(a) Correlation between KRAS AI and PAMG score, including Spearman’s ($\rho$) correlation coefficients with corresponding p-value.

(b) PAMG score across KRAS AI classes. Statistical significance was evaluated using a Jonckheere-Terpstra test ($p=0.012$).

**Supplementary Figure 5. KRAS allelic imbalance in PDO models derived from primary tumors and metastatic lesions**

(a) KRAS AI in PDO derived from primary tumors ($n = 89$) and metastatic lesions ($n = 18$). The four matched primary–metastasis pairs were excluded from the unpaired comparisons in panels a and b (Mann–Whitney U test, $P = 0.069$).

(b) Distribution of KRAS AI classes according to sample origin (Cochran–Armitage trend test, $P = 0.116$).

(c) KRAS AI distribution according to sample origin and disease stage. P-values were calculated using pairwise Mann–Whitney U tests.

(d) KRAS AI in four matched pairs of PDO derived from primary tumors and metastatic lesions from the same patients. Model identifiers, KRAS mutations and individual KRAS AI values are indicated.

**Supplementary Table 1. Characteristics of patient-derived PDAC models and KRAS allelic imbalance measurements.** Model identifiers, initial model type, KRAS mutation, quantitative KRAS allelic imbalance measurements, corresponding AI classes, differences between matched PDO and PDX models, tumor origin and classification agreement are provided.
